# Complete Long Fragment Read (cLFR): A method for analyzing millions of single molecule full-length mRNA transcripts

**DOI:** 10.64898/2026.12.23.776515

**Authors:** Xuhuiqun Zhang, Ying Cai, Siwei Liang, Snezana Drmanac, Radoje Drmanac, Brock A. Peters

## Abstract

Accurate full-length transcript sequencing is critical for understanding alternative splicing, gene-fusions, transcript editing, and other elements of gene expression. Currently, there are few systems or methods that can generate this type of data in a high throughput, high accuracy, and low cost per base manner. Here we describe a novel sequencing library preparation method, Complete Long Fragment Read (cLFR), that provides cost-effective full-length single cDNA molecule data utilizing high-accuracy low-cost MPS reads. This is achieved through an automated process of unique molecular identifier (UMI) barcoding and amplifying full-length cDNA molecules followed by rare random fragmenting, circularization, and then controlled extension. The result is a series of 600-800 base pair molecules, each covering different portions of the original transcript, and all sharing the same barcode (co-barcoding). After sequence analysis on a CoolMPS 600 platform it is possible to use the barcode information to assemble over 60 million full-length transcripts from a single flowcell. Importantly, up to 16 samples (∼4 million transcripts per sample) can easily be multiplexed per library making the process very flexible and efficient. In this study we describe the method and generate high-quality full-length transcriptome data for the Universal Human Reference RNA (UHRR), Genome in a Bottle (GIAB) sample HG002, and the External RNA Controls Consortium (ERCC) mix.

## Introduction

Low cost, highly accurate second-generation sequencing (NGS) technologies have enabled the exploration of human biology at an unprecedented pace and scale. One area this has especially been true is in the analysis of RNA. Vast amounts of data have been generated exploring the expression levels of mRNA in samples as well as exploring the complete set of exons that are expressed in tissues across a multitude of organisms. More recently, these analyses have been extended to single-cell^1^ and spatial transcriptomics^2^, enabling gene expression profiling at cellular resolution and within tissue architecture. The one shortfall of NGS for mRNA studies has been that full-length sequencing of individual transcript molecules is not possible. As such, this data fails to capture the unique combinations of exons that are joined together during the process of splicing. A recent computational examination^3^ of this problem found theoretically only about 50% of transcripts can be uniquely identified using short NGS reads. Moreover, being able to sequence single full-length mRNA molecules facilitates the discovery of novel transcripts and previously unannotated genes. This is particularly important in non-model organisms or in tissues where the transcriptome is not well-characterized.

One reason full-length transcript sequencing is less often utilized is that it requires read lengths longer than typically possible with NGS. Third generation methods have been available for many years now and have improved significantly in quality and throughput from when they were initially released. That said, these methods require the acquisition of special instruments and still tend to have higher error rates than NGS. The ideal solution would be to enable long read information on high-quality low-cost NGS systems. Here we describe complete Long Fragment Read (cLFR), a novel library processing method that can be run on NGS platforms and therefore takes advantage of the benefits of NGS while generating long read data similar to third generation platforms. cLFR utilizes the concept of co-barcoding^4^, a process that adds the same barcode sequence to all subfragments of the original long DNA molecule and first enabled for phased genome analysis^5,6^. After sequencing the subfragments and the barcodes, this information can be used to assemble the original DNA molecule sequence by connecting reads that share the same barcode. In this report, we focus on using cLFR for mRNA analysis, but it can be used for any application where contiguous read lengths of up to ∼8 kb are desired.

## Results

The first step in cLFR involves attaching unique molecular identifier (UMI) and sample barcodes to single long DNA molecules. For analyzing mRNA the barcodes are added as part of the primer used for cDNA synthesis by reverse transcriptase. Next the barcoded cDNA molecules are amplified using a high-fidelity uracil-tolerant PCR polymerase to generate ∼10,000 copies of each barcoded molecule. One base random gaps are created in each molecule through the removal of uridine bases incorporated during the PCR step. A 3’ branch ligation reaction is performed to incorporate an adapter at the location of each gap. Another round of PCR using a primer from the barcoded adapter and the newly incorporated adapter is performed followed by circularization of these amplified products. A ∼700 base controlled primer extension copying the barcode and polymerizing into the 3’ end of the molecule is followed by a final 3’ branch ligation and PCR (Figure 1). The net result of this process is a set of 600-800 base pair molecules, each with the same UMI, covering the entire length of the original long DNA molecule.

**Figure 1.**
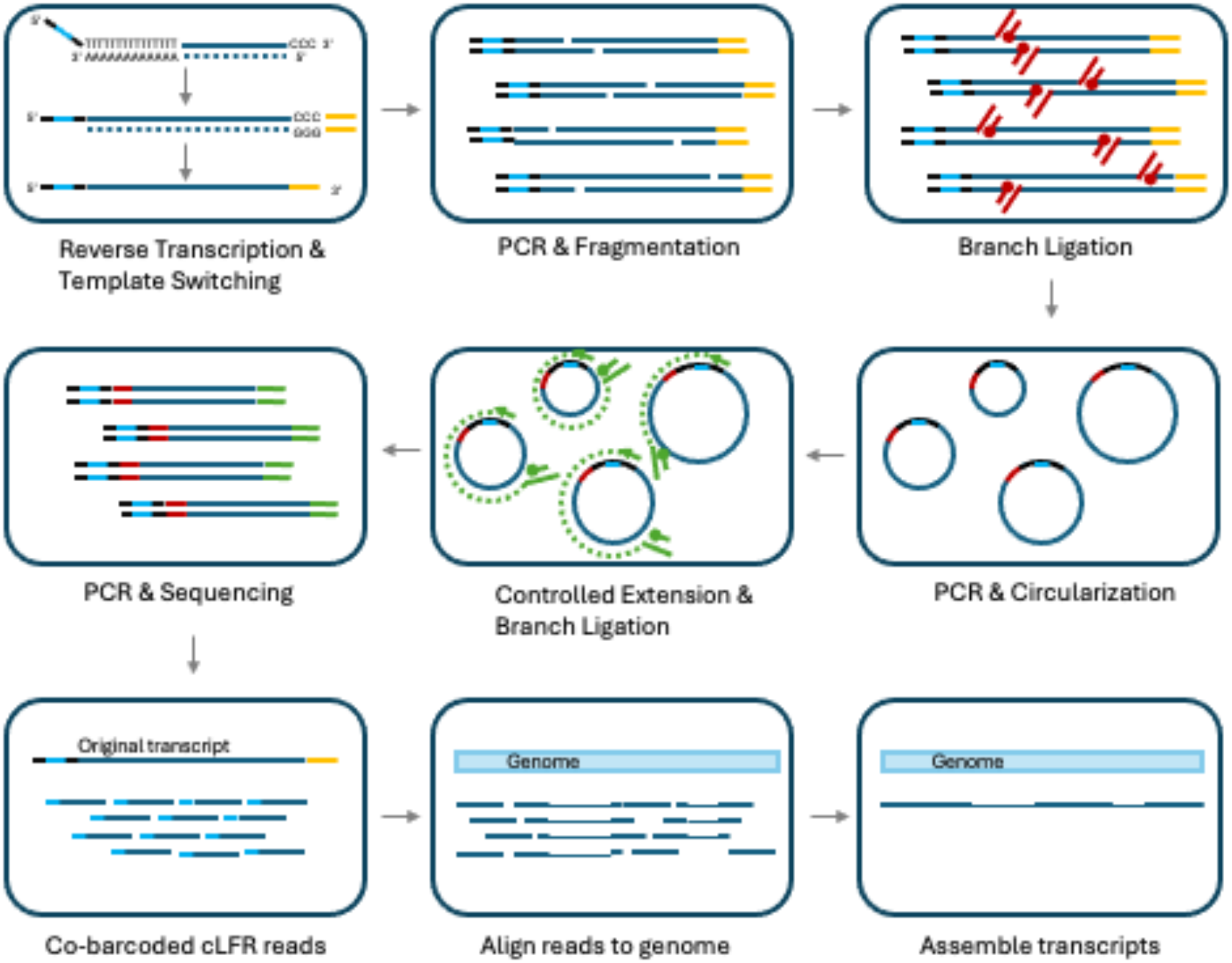
Overview of cLFR method. The cLFR method starts by converting mRNA molecules into first strand cDNA with a polyT oligonucleotide containing adapter sequence, a unique molecular identifier (UMI), and a sample barcode on the 3’ side of the transcript using a reverse transcriptase. An additional adapter sequence on the 5’ side of the transcript is added using a template switching oligonucleotide. This is followed by PCR with a low concentration of dUTP resulting in most copies of transcripts having less than one uracil base randomly incorporated. Next a one base gap is introduced to the copied transcripts by removal of the uracil base. 3’ branch ligation introduces a second adapter sequence enabling PCR to generate a series of overlapping molecules. These PCR products are circularized and then a controlled extension reaction copies all of the adapter sequence and extends into the 5’ end of the transcript molecules. A second branch ligation and another round of PCR is performed resulting in a series of molecules that cover the entirety of the original transcript and share a common UMI. The resulting library is sequenced using a short-read sequencing platform, with sequencing reads providing comprehensive coverage across the full length of the transcript. For bioinformatic analysis, sequencing reads sharing the same UMI are grouped, then mapped to the reference genome, and assembled based on their genomic alignment and overlapping sequences.

To evaluate the performance of cLFR we first generated 4 independent replicate libraries consisting of approximately 2 million full-length transcripts from the Universal Human Reference RNA (UHRR) and HG002, respectively. Sample barcodes and UMI were incorporated at the cDNA synthesis step so that UHRR and HG002 reads could be separated during analysis. To each replicate External RNA Controls Consortium (ERCC) synthetic RNA was added at a concentration of approximately 5% by mass. 1.2 terabases (TB) of sequence data were generated using SE600 reads on single flowcell run on a CoolMPS 600 platform to an expected read depth per transcript of ∼40×. After sequencing, fastq files were split by sample barcode as well as randomly down-sampled to 20× and 8× read depth. Each fastq file was processed with a custom pipeline that first mapped reads to the genome, grouped reads by UMI, and then converted overlapping read coverage from each UMI into a single assembled fasta sequence. Additional steps, explained further in the Methods, were added to filter artifacts. Fasta files were finally processed using the SQANTI3 QC module^7^ to analyze the quality of resulting assembled transcripts. Each 40X depth replicate contained 1.6-2.0 million transcripts with an average size of ∼1.7 kb (Figure 2a-b and Supplementary Figure 1). 20× down-sampled replicates showed little difference from 40× depth replicates in terms of size and total number (Figure 2a-b). 8× down-sampling resulted in about 5-14% fewer transcripts (Table 1, Supplementary Table 1) and a slight reduction in very long transcripts (>5 kb, Figure 2a-b). For comparison, we also analyzed a publicly available long read data set of UHRR generated by the PacBio Revio system (https://downloads.pacbcloud.com/public/dataset/Kinnex-full-length-RNA/). 1.6M PacBio full length nonconcatemer reads (FLNC) were processed using the same SQANTI3 QC module^7^. PacBio and cLFR data showed similar transcript length profiles, although the PacBio data had a slight enrichment in fragments around 1 kb, possibly due to differences in UHRR batches or size selection during library preparation (Figure 2a).

**Figure 2.**
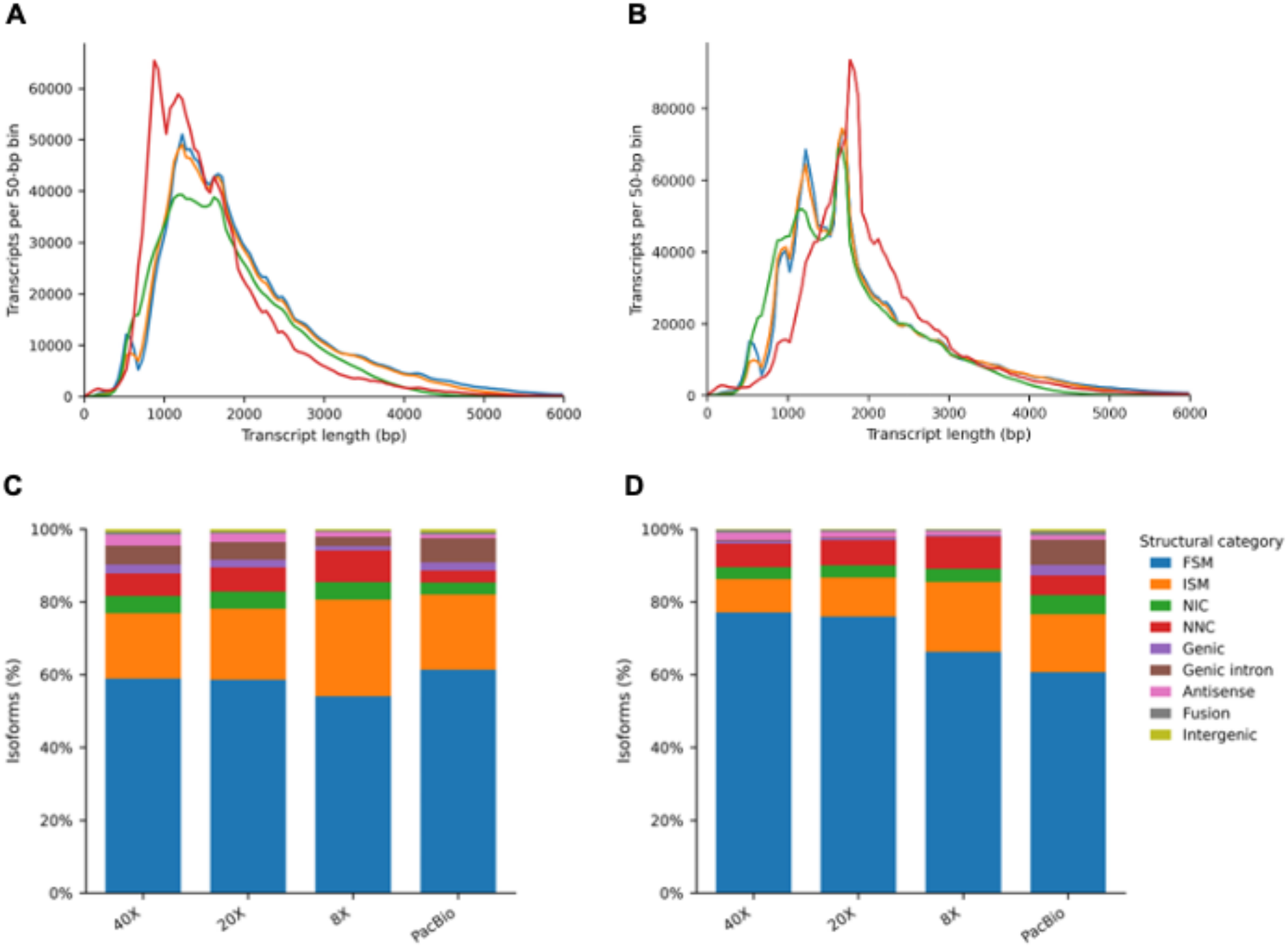
SQANTI3 analysis of cLFR data. Plots of transcript counts versus transcript length for 40X (blue), 20X (orange), and 8X (green) depths of replicate 1 of cLFR data for UHRR (A) and HG002 (B) were plotted from the classification file output from SQANTI3. For comparison, a similar amount of transcripts were plotted from a publicly available PacBio dataset (red). The percent of all isoforms fitting a particular SQANTI3 structural category with plotted for UHRR (C) and HG002 (D). For further information regarding the specific criteria for each structural category please refer to Pardo-Palacios et al.^3^ Classes with abbreviations are listed below: full-splice-match (FSM), incomplete-splice-match (ISM), novel-in-catalog (NIC), and novel-not-in-catalog (NNC).

**Table 1.**
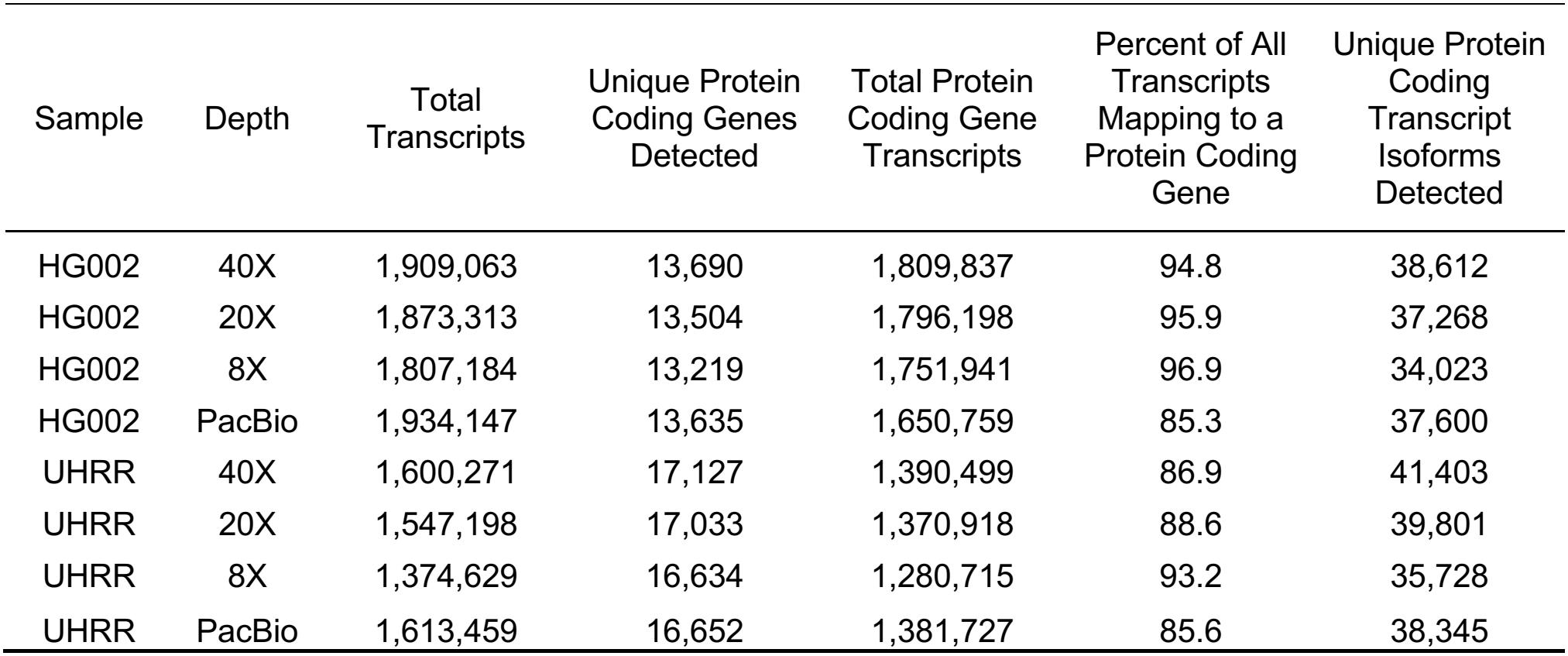
Library statistics.

| Sample | Depth | Total Transcripts | Unique Protein Coding Genes Detected | Total Protein Coding Gene Transcripts | Percent of All Transcripts Mapping to a Protein Coding Gene | Unique Protein Coding Transcript Isoforms Detected |
|---|---|---|---|---|---|---|
| HG002 | 40X | 1,909,063 | 13,690 | 1,809,837 | 94.8 | 38,612 |
| HG002 | 20X | 1,873,313 | 13,504 | 1,796,198 | 95.9 | 37,268 |
| HG002 | 8X | 1,807,184 | 13,219 | 1,751,941 | 96.9 | 34,023 |
| HG002 | PacBio | 1,934,147 | 13,635 | 1,650,759 | 85.3 | 37,600 |
| UHRR | 40X | 1,600,271 | 17,127 | 1,390,499 | 86.9 | 41,403 |
| UHRR | 20X | 1,547,198 | 17,033 | 1,370,918 | 88.6 | 39,801 |
| UHRR | 8X | 1,374,629 | 16,634 | 1,280,715 | 93.2 | 35,728 |
| UHRR | PacBio | 1,613,459 | 16,652 | 1,381,727 | 85.6 | 38,345 |

The majority of transcripts ∼60% and ∼75% for UHRR and HG002, respectively, were characterized as full splice match (FSM) by SQANTI3 (Figure 2c-d). The FSM category defines those transcripts which match a known reference transcript and are generally considered the highest quality transcripts. Overall, cLFR data at different levels of depth and PacBio data matched similar of amounts of transcripts to the different structural categories (Figure 2c). Differences in structural category matches between UHRR and HG002 are likely due to differences in handling of the RNA material and differences in the sample tissue types (UHRR was processed from 10 cell lines by Agilent Technologies, Inc. and HG002 was isolated from the B cell line GM24385 by us using a Qiagen RNA isolation kit). Over 85% of assembled cLFR transcripts mapped to a protein coding gene (Table 1, Supplementary Table 1). Each replicate detected transcripts from >16,500 and >13,000 unique protein coding genes (out of a total 23,772 from GENCODE v50) for UHRR and HG002, respectively. In both cases over 35,000 unique transcript isoforms mapped back to those genes suggesting that the average number of isoforms per coding gene in these samples was around 3. These numbers were very similar to the results for PacBio (Table 1).

To explore how reproducible cLFR data is we determined the pair-wise Spearman’s rank correlation coefficient between replicates of UHRR and HG002 (Figure 3a-b). Overall, concordance was very high between independent replicates with Spearman’s correlations of ∼0.92 and ∼0.94 for UHRR and HG002, respectively. Counts per million (CPM) FSM transcripts were also plotted between PacBio and different depths of coverage of cLFR (Figure 3c-h). Correlation between PacBio and cLFR at differing depths was fairly high for the UHRR (0.77-0.80) and HG002 (0.71-0.75) samples. Finally, we examined the expression of the ERCC transcripts against their known input amounts. This also showed a high level of concordance with a Spearman’s correlation of 0.85 (Supplementary Figure 1). Taken together, these data suggest that cLFR data is consistent across replicates and can be used in a quantitative manner.

**Figure 3.**
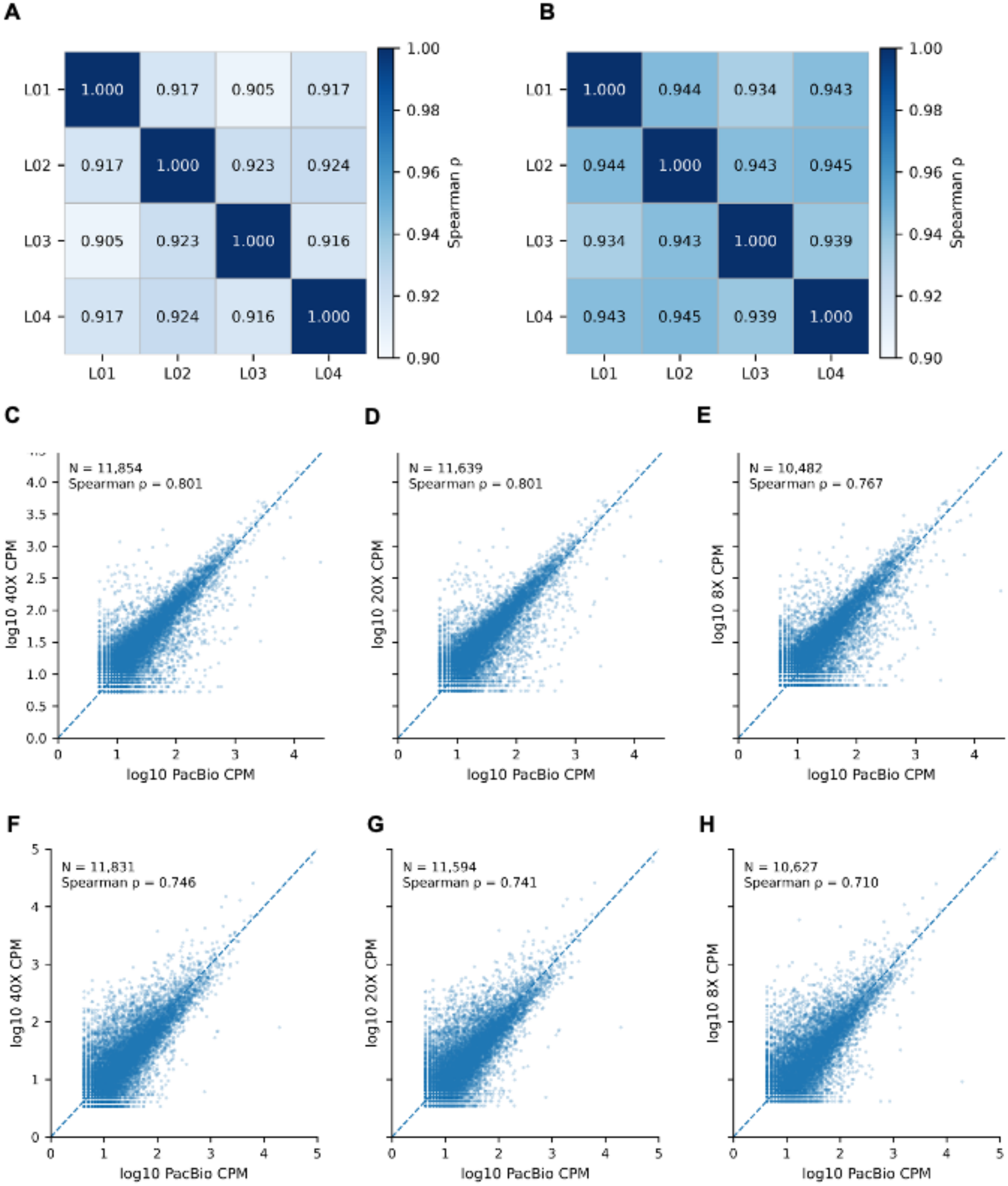
Transcript count correlation. Pairwise Spearman’s rank correlation coefficients were calculated between cLFR replicates for FSM transcripts with 5 or more copies in each replicate for UHRR (A) and HG002 (B). Counts per million (CPM) of FSM transcripts of 40X (C), 20X (D), and 8X (E) depth of replicate 1 of UHRR data and 40X (F), 20X (G), and 8X (H) depth of replicate 1 of HG002 data were plotted against PacBio data and Spearman’s rank correlation coefficients were calculated.

One of the important advantages of full-length transcriptome data is to find alternative splicing and to link that splicing to specific alleles. Phased genomic variant data for HG002 were generated using stLFR^6,8^ and the Complete Genomics cWGS pipeline, these variants were then used by LongcallR^9^ to label transcripts as allele 1, 2, or unknown and find allele specific splicing and expression events. After filtering for high confidence candidates (p ≤ 0.05), 212 allele specific splicing junctions were found in 84 genes. One interesting example of allele specific alternative splicing was identified in the gene *PRKCD* (Figure 4a). In transcripts from allele 2, approximately half contain an extra exon that is almost never spliced into transcripts from allele 1 In addition to detection full length splicing variants and accurate quantitation of transcripts, cLFR enables accurate base calling. As an example, cLFR was able to detect RNA editing in the gene *CTSS* (Figure 4b), a gene that is known to be heavily edited^10^, and place those edits into the context of individual transcripts. This gives a much more powerful view of how individual transcripts can contain many sites of editing or can be completely unedited. This sort of information really isn’t possible without full-length transcriptome sequencing.

**Figure 4.**
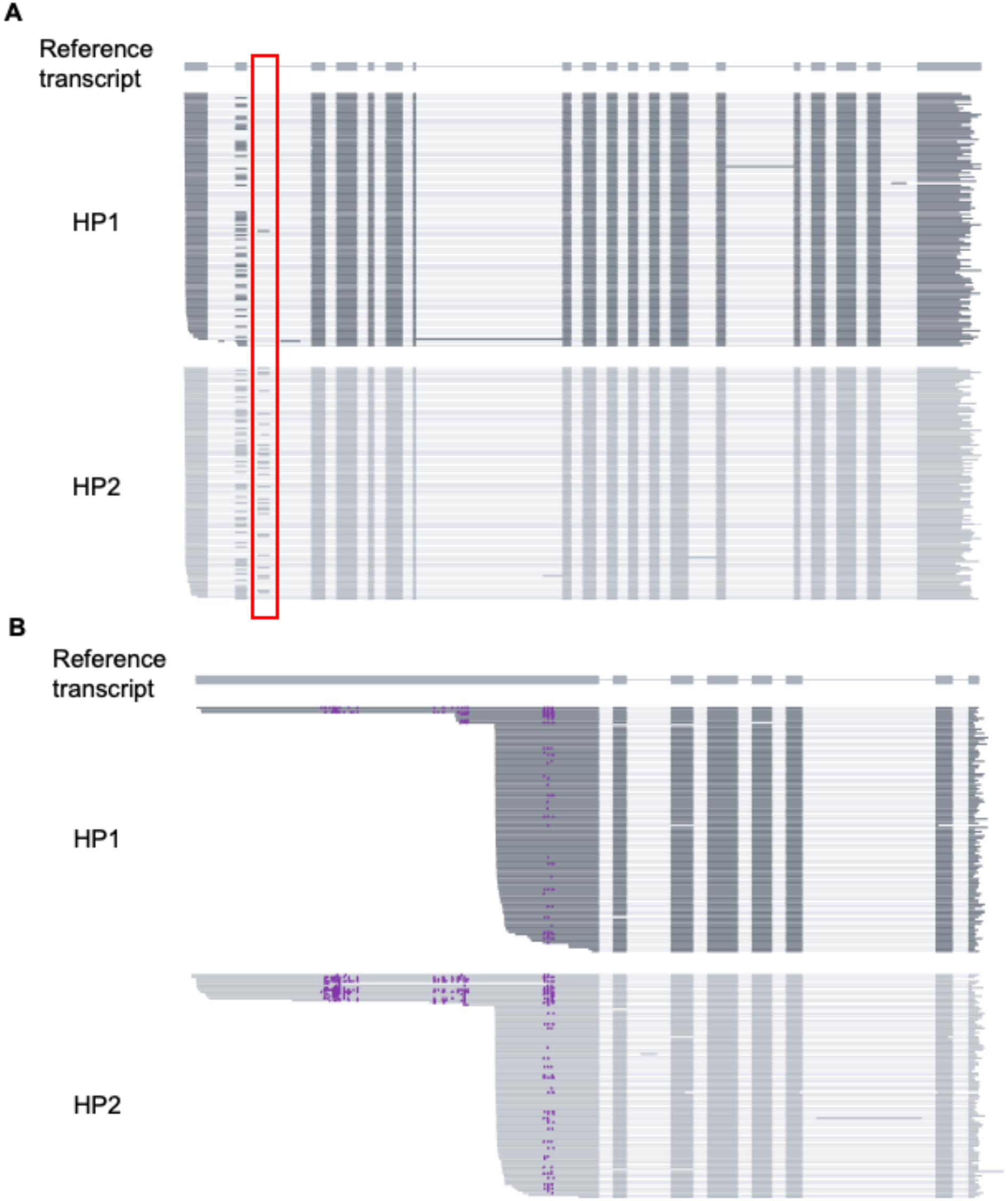
Examples of alternative splicing and RNA editing found with cLFR. All transcripts per locus expressed in HG002 are shown for PRKCD (A) and CTSS (B). An extra exon is spliced into roughly half of *PRKCD* transcripts coming from allele 2 (HP2) as highlighted by the red rectangle. The gene *CTSS* is known to have a large amount of RNA editing. cLFR was able to identify these edits (highlighted in purple), primarily adenosine to inosine (read as guanosine in sequencing), in both alleles.

## Discussion

Here we describe a high-throughput, high-quality library processing method to enable full-length whole transcriptome sequencing on high-accuracy, low-cost second-generation sequencing platforms. Our method builds on the concept of co-barcoding, previously used for genomic analysis, to now enable full assembly of DNA (or RNA converted to DNA) molecules up to ∼8 kb in length utilizing more informative and cost-effective SE600 NGS reads. Transcript expression variation between cLFR replicates was low with Spearman’s rank correlation coefficients averaging above 0.92 and cLFR replicates were also closely correlated with PacBio data. Pairing phased genomic data with cLFR demonstrated the detection of allele specific alternative splicing and expression and the discovery of transcripts with RNA editing. In addition, the cLFR process is amenable to full automation.

At a sequencing depth per molecule as low as 8× in SE600 reads, cLFR enabled assembly of full-length transcripts at a rate similar to that of PacBio based transcriptome sequencing. Recently implemented high-quality SE600 reads (similar in length to Sanger sequencing reads) are a critical component of the cLFR process enabling accurate reference-based (as described in this paper) or possibly *de novo* transcript assembly. The high throughput of greater than 5 billion SE600 reads per 2-day run on high-density DNA arrays allows cost effective analysis of many samples. Importantly, SE600 reads are almost two-fold less expensive per gigabase than typical PE150 reads as twice as many bases are generated per flowcell and there are no reagents needed to switch strands for sequencing from the opposite side of the molecule (as is needed in PE150).

Although we focused on transcriptome analysis for this study, cLFR can be used for many other potential applications (*e*.*g*., 16S/23S full-length rRNA analysis). Any analysis that needs contiguous sequence reads of DNA up to ∼8 kb could potentially benefit from the high-quality and low-cost of this method. In addition, for this paper we focused on full length assembly of transcripts which necessitated around 8× oversampling of each molecule. However, there are likely analyses where complete coverage across each molecule is unnecessary. In these cases, it would be possible to sequence at much lower depths per molecule and enabling a much lower cost of sequencing per molecule. For example, starting with 100 million cDNA molecules per sample and 100-300 million SE600 reads, a directional whole transcriptome (WTS) can be generated. This would cover the entire length of transcripts enabling detection of all splice variants combined with precise expression level measurements. Low coverage cLFR has many advantages over random-priming based whole transcriptome sequencing such as avoiding most of the intronic RNA and rRNA without the need for costly depletion steps. This flexible and cost-effective use of the cLFR process and CoolMPS 600 sequencing platform for many applications is highly advantageous.

## Methods

### Reference RNA

UHRR (Agilent Technologies) and ERCC RNA Spike-In Mix (Invitrogen) were purchased from the respective manufacturers.

### Total RNA isolation

Total RNA was isolated from cell lines following the RNeasy Mini Kit (Qiagen) protocol (https://www.qiagen.com/us/resources/resourcedetail?id=f646813a-efbb-4672-9ae3-e665b3045b2b&lang=en). Briefly, approximately 1 million cells from GM24385 were pelleted and lysed with 350 μL of lysis buffer. After homogenizing for 1 min by vortexing, 350 μL of 70% ethanol was added, and the 700 μL of the samples was loaded to a DNA removing spin column. The spin column was washed with wash buffers and then eluted with 50 μL RNase-free water.

### cDNA synthesis

cDNA was synthesized following a modified version of the SMARTScribe Reverse Transcriptase (Takara Bio) Protocol (https://www.takarabio.com/documents/User%20Manual/SMARTScribe%20Reverse%20Transcriptase%20Protocol/SMARTScribe%20Reverse%20Transcriptase%20Protocol-At-A-Glance%20%28PT4080-2%29_072915.pdf?srsltid=AfmBOoqA3_8DeYspnK8OdYNv5HoGweoPKOG3FYLQtKzMiMSMCzFByYID). UHRR and HG002 total RNA were each prepared in four replicates, with each replicate assigned a unique sample barcode. In each reaction volume of 4 μL, 1 μL of 20 μM poly-T primer with UMI and sample barcode were annealed with 300 ng total RNA and 5% by mass ERCC at 72°C for 3 minutes. Reverse transcription and template switching were performed in a 10-μL reaction containing 4 μL annealed sample, 2 μL 5× First-Strand Buffer, 1 μL of 40 μM template switching oligo, 1 μL 10 mM dNTP, 1 μL 20 mM DTT, and 1 μL (100 U/μL) SMARTScribe reverse transcriptase. This reaction was incubated at 42°C for 90 minutes and terminated by adding 4 μl of 60 mM EDTA. The synthesized cDNA sample was purified with a 2× volume of AMPure XP beads (Beckman) and eluted with 20 μL of 1X TE buffer. cDNA was quantified by 12-cycle PCR in a 10-μL reaction mixture containing 2 μL of synthesized cDNA, 5 μL of KAPA HiFi HotStart ReadyMix (Roche Sequencing), 500 pM of each primer, and 1 M betaine. The reaction was incubated at 98°C for 3 min, followed by 12 cycles of 98°C for 15 s, 62°C for 30 s, and 72°C for 5 min. The initial cDNA concentration was estimated based on an assumed PCR amplification efficiency of 1.85-fold per cycle.

### cLFR library preparation

Four independent replicate libraries were prepared. Each library preparation started with 12 pg of pooled cDNA from eight samples (four UHRR and four HG002, 1.5 pg per sample). The cDNA was amplified in a 75 μL PCR mix containing 37.5 uL KAPA HiFi HotStart Uracil+ Ready Mix (Roche Sequencing), 500 pM of each primer, 1M betaine, and 500 pM dUTP. The reaction was incubated for 3 minutes at 98°C followed by 17 cycles of 15 seconds at 98°C, 30 seconds at 62°C, and 5 minutes at 72°C. The PCR product was purified with a 1× volume of AMPure XP beads (Beckman). Four fifths of the PCR product was size selected for DNA 1.5 kb in length and greater with a 1× volume of AMPure XP beads (Beckman) with modified buffer, following a customized protocol (https://www.protocols.io/view/dna-size-selection-1kb-and-clean-up-using-an-optim-dm6gpyppgzpn/v1). The size-selected fraction was then recombined with the remaining one fifth of the original PCR product. The recombined PCR product was end-blocked and uracil digested in 50 μL of 1× Terminal Transferase Buffer (New England Biolabs, NEB) containing 250 μM CoCl2, 80 units Terminal Transferase (NEB), 200 μM ddATP, 20 units uracil-DNA glycosylase (UDG; NEB), and 40 units Apurinic/apyrimidinic Endonuclease 1 (APE1; NEB). The reaction was incubated for 30 minutes at 37°C, then purified with a 1× volume of AMPure XP beads (Beckman). Next, a 3 μM concentration of branch adapter was ligated to the uracil digested sample with 400 units T4 ligase (NEB) in 50 μL ligase buffer containing 50 mM Tris-HCl (pH 8.3), 10 mM MgCl2, 0.05 mg/mL BSA, 1 mM ATP, and 10% PEG-8000. The reaction was incubated with 54 cycles of 30 seconds at 15°C and 30 seconds at 37°C, then purified with a 1× volume of AMPure XP beads (Beckman). The ligation product was amplified in a 75 uL PCR mix containing 37.5 uL KAPA HiFi HotStart Ready Mix (Roche Sequencing) and 500 pM of each primer. The PCR mix was incubated for 3 minutes at 98°C followed by 7 cycles of 15 seconds at 98°C, 30 seconds at 62°C, and 5 minutes at 72°C. The PCR product was purified with a 1× volume of AMPure XP beads (Beckman). Four fifths of the PCR product was size selected for DNA 1.5 kb in length and greater with a 1× volume of AMPure XP beads (Beckman) with modified buffer and then recombined with the remaining on fifth of the PCR product. The resulting product was single-strand circularized in a 40 μL denaturization reaction with 10 μM splint oligo, and 100 mM NaOH, incubated for 5 minutes at room temperature, neutralized with 4 μL of 1 M Tris-HCl buffer (pH7.0), and ligated with 640 units of T4 ligase in a 120 μL reaction containing 50 mM potassium acetate, 25 mM Tris-acetate (pH 7.5), 7.5 mM magnesium acetate, 2.5 mM ATP, and 0.4 mM DTT. Circularized product was digested with 60 units of Exonuclease I (NEB) and 100 units of Exonuclease III (NEB) to remove any remaining linear product and then purified with a 2.5× volume of AMPure XP beads (Beckman). The controlled primer extension was performed on 40 fmol of circles in a 30 μL 1× ThermoPol Buffer (NEB) containing 400 pM primer, 13 pmol dNTP, and 1.5 units Taq DNA polymerase (NEB). The reaction was incubated for 2 minutes at 95°C, 1.5 minutes at 54°C, and 10 minutes at 68°C. Next, a 3 μM concentration of branch adapter was ligated to the controlled primer extension product using 400 units T4 ligase (NEB) in 50 μL ligase buffer containing 50 mM Tris-HCl (pH 8.3), 10 mM MgCl2, 0.05 mg/mL BSA, 1 mM ATP, and 10% PEG-8000. The reaction was incubated for 1 hour at room temperature and purified with a 2× volume of AMPure XP beads (Beckman). The ligation product was amplified in a 60 uL PCR mix containing 30 uL KAPA HiFi HotStart Ready Mix (Roche Sequencing), and 500 pM of each primer. The reaction was incubated for 3 minutes at 98°C followed by 8 cycles of 15 seconds at 98°C, 30 seconds at 62°C, and 1 minutes at 72°C. The PCR product was purified with a 1× volume of AMPure XP beads (Beckman).

### CoolMPS 600 sequencing

The four replicate libraries were individually converted into DNA nanoballs (DNBs) using the One-Step DNB preparation method (Complete Genomics) and loaded onto four separate lanes of a 25-μm CoolMPS 600 flow cell. Sequencing was performed on the CoolMPS 600 sequencer (Complete Genomics) using the SE600 kit, with a read configuration comprising a 10-bp sample barcode, a 15-bp UMI, and a 600-bp insert.

### stLFR and PCR-free genomic library preparation

High molecular weight DNA was isolated from cell line GM24385 as previously described^6,8^. The HG002 stLFR library was made following the manufacturer’s protocol (Complete Genomics). For improved variant calling a PCR free HG002 library was generated using a DNBSEQ Fast PCR-FREE FS Library Prep Set (Complete Genomics).

### DNBSEQ-T7 sequencing and cWGS pipeline analysis

stLFR and PCR-free libraries were sequenced on a DNBSEQ-T7 high-throughput DNA sequencer using a PE150 sequencing kits. This library was also sequenced on a DNBSEQ-T7 high-throughput DNA sequencer using a PE150 sequencing kit. The fastq files from the stLFR and PCR-free data were analyzed together using the Complete Genomics cWGS pipeline (https://github.com/Complete-Genomics/DNBSEQ_Complete_WGS/tree/main). The resulting phased vcf file was used in the LongcallR program as described below.

### cLFR assembly pipeline

Fastq files were split by sample barcode as well as randomly down-sampled to 20X and 8X read depth. Single-end 600-bp reads (SE600) were demultiplexed using the random UMI incorporated during cDNA synthesis and quality/adapter-trimmed with BBDuk (part of the BBMap package, Bushnell B. - sourceforge.net/projects/bbmap/). Trimmed reads were aligned to the reference genome with minimap2^11,12^; the alignments were name and coordinate-sorted so that all reads sharing a barcode were grouped. For each barcode supported by ≥ 25 reads (∼8× depth for 1.8-kb mRNA library), reads were locally assembled with StringTie^13^ to infer the genomic blocks (pseudo-exons) spanned by the source molecule. For each block, SAMtools^14^ consensus was run on the barcode-restricted reads after trimming 2 bp from each block boundary to exclude low-confidence, soft-clip-prone edge bases. Trimmed boundaries were then replaced with the corresponding reference-genome dinucleotides. Block consensus sequences were concatenated in genomic order, sequences <400 bp were discarded, and residual N bases were stripped to yield the initial consensus fasta. Finally, consensus sequences were mapped back to the reference transcriptome with minimap2^11,12^ and reverse-complemented as required by the resulting alignment orientation to yield strand-consistent sequences, producing the final consensus fasta. The complete pipeline code for this process can be found at https://github.com/Complete-Genomics/cLFR_Release.

### cLFR data analysis

The SQANTI3 QC module^7^ was used to analyze the output fasta files using the following script:

python sqanti3_qc.py \

--isoforms data.fa \

--fasta \

--refGTF gencode.v50.chr_patch_hapl_scaff.annotation.gtf \

--refFasta GCA_000001405.15_GRCh38_no_alt_analysis_set.fna \

--CAGE_peak ref_TSS_annotation/human.refTSS_v3.1.hg38.bed \

--polyA_motif_list mouse_and_human.polyA_motif.txt \

-o data \

-d out \

-t 50 \

--report both

The classification file output from the SQANTI3 QC module was used for most calculations. Custom scripts to plot data were written using ChatGPT-5.6 and are available on Zenodo^15^. For alternative splicing analysis and RNA editing, LongcallR was used to generate candidate results. To generate results with LongcallR, fasta files were first mapped to GCA_000001405.15_GRCh38_no_alt_analysis_set.fna with minimap2 using the following script:

minimap2 \

-t 50 \

-ax splice:hq \

-uf \

GCA_000001405.15_GRCh38_no_alt_analysis_set.fna \

data.fa \

> out.sam

The resulting sam file was sorted and indexed with samtools. The sorted bam file from this process, along with a phased vcf file for HG002, generated with the cWGS pipeline, were used as input for the LongcallR script:

longcallR \

--bam-path sorted.bam \

--ref-path GCA_000001405.15_GRCh38_no_alt_analysis_set.fna \

--output out \

--preset hifi-masseq \

--direct-haplotag

--input-vcf HG002.phased.vcf \

-t 50 \

-a gencode.v50.chr_patch_hapl_scaff.annotation.gtf longcallR ase \

--bam out.phased.bam \

--output ase \

-t 50 \

-a gencode.v50.chr_patch_hapl_scaff.annotation.gtf longcallR asj \

--bam-file out.phased.bam \

-f GCA_000001405.15_GRCh38_no_alt_analysis_set.fna \

--output-prefix asj \

-t 50 \

-a gencode.v50.chr_patch_hapl_scaff.annotation.gtf

The phased bam and vcf file output from LongcallR were used with custom scripts^15^ to generate Figure 4.

## Acknowledgements

The authors used ChatGPT (OpenAI; GPT-5.6) to assist with development and refinement of computational analysis workflows, code development, and troubleshooting. All analyses, results, interpretations, and manuscript content were reviewed and verified by the authors.

## Author contributions

XZ, SD, RD, and BAP developed the cLFR protocol. XZ performed all of the lab work and sequencing library generation for cLFR. SW generated and sequenced the stLFR library for HG002. YC and BAP developed the cLFR analysis pipeline. XZ, YC, and BAP analyzed the results. XZ, YC, and BAP drafted the paper. All authors reviewed and revised the manuscript.

## Supplementary tables and figures

Supplementary Figure 1. ERCC expression analysis

Supplementary Table 1. Library statistics for all replicates

## References

1. Baysoy, A., Bai, Z., Satija, R. & Fan, R. The technological landscape and applications of single-cell multi-omics. Nat. Rev. Mol. Cell Biol. 24, 695–713 (2023).

2. You, Y. et al. Systematic comparison of sequencing-based spatial transcriptomic methods. Nat. Methods 21, 1743–1754 (2024).

3. Ferrer-Bonsoms, J. A., Morales, X., Afshar, P. T., Wong, W. H. & Rubio, A. On the identifiability of the isoform deconvolution problem: application to select the proper fragment length in an RNA-seq library. Bioinformatics 38, 1491–1496 (2022).

4. Peters, B. A., Liu, J. & Drmanac, R. Co-barcoded sequence reads from long DNA fragments: a cost-effective solution for â €œperfect genomeâ € sequencing. Front. Genet. 5, (2015).

5. Peters, B. A. et al. Accurate whole-genome sequencing and haplotyping from 10 to 20 human cells. Nature 487, 190–195 (2012).

6. Wang, O. et al. Efficient and unique cobarcoding of second-generation sequencing reads from long DNA molecules enabling cost-effective and accurate sequencing, haplotyping, and de novo assembly. Genome Res. 29, 798–808 (2019).

7. Pardo-Palacios, F. J. et al. SQANTI3: curation of long-read transcriptomes for accurate identification of known and novel isoforms. Nat. Methods 21, 793–797 (2024).

8. Wang, O., Cheng, X., Drmanac, R. & Peters, B. A. A Simple Cost-Effective Method for Whole-Genome Sequencing, Haplotyping, and Assembly. in Haplotyping (eds Peters, B. A. & Drmanac, R.) vol. 2590 101–125 (Springer US, New York, NY, 2023).

9. Huang, N. et al. SNP calling, haplotype phasing and allele-specific analysis with long RNA-seq reads. Nat. Methods https://doi.org/10.1038/s41592-026-03045-6 (2026) doi:10.1038/s41592-026-03045-6.

10. Stellos, K. et al. Adenosine-to-inosine RNA editing controls cathepsin S expression in atherosclerosis by enabling HuR-mediated post-transcriptional regulation. Nat. Med. 22, 1140–1150 (2016).

11. Li, H. New strategies to improve minimap2 alignment accuracy. Bioinformatics 37, 4572–4574 (2021).

12. Li, H. Minimap2: pairwise alignment for nucleotide sequences. Bioinformatics 34, 3094–3100 (2018).

13. Pertea, M. et al. StringTie enables improved reconstruction of a transcriptome from RNA-seq reads. Nat. Biotechnol. 33, 290–295 (2015).

14. Danecek, P. et al. Twelve years of SAMtools and BCFtools. GigaScience 10, giab008 (2021).

15. Peters, B. A. Analysis tools for cLFR publication. Zenodo 10.5281/ZENODO.25074274 (2026).

